# Enhancement of cone signal transmission during synaptic remodeling in rd10 mice

**DOI:** 10.64898/2026.11.30.770299

**Authors:** Annabelle N. Tran, Riya S. Iyer, Paul J. Bonezzi, Gordon L. Fain, Alapakkam P. Sampath

**Affiliations:** Jules Stein Eye Institute, Department of Ophthalmology, David Geffen School of Medicine, University of California Los Angeles, Los Angeles, CA; Harvard Westlake School, Los Angeles, CA

**Keywords:** retinal degeneration, rd10, homeostatic plasticity, bipolar cells, cone photoreceptors

## Abstract

**PURPOSE:** Cone photoreceptors remodel during retinal degeneration in rd10 mice, losing outer segments and synaptic pedicles. Recordings from single cells show, however, that photoresponses persist and can be conveyed to second-order neurons. We sought to characterize the dynamics of this plasticity by measuring changes in the responsiveness of cones and bipolar cells across whole retina during degeneration.

**METHODS:** We recorded pharmacologically isolated a-waves (cones) and b-waves (ON bipolar cells) from whole rd10 mouse retinas using *ex vivo* electroretinograms at ages that span rod degeneration. We additionally made patch-clamp recordings of photocurrents from rod bipolar cells in rd10 retinal slices.

**RESULTS:** We show that the amplitudes of isolated a-waves and b-waves decline continuously during degeneration, but the ratio of b-wave to a-wave maximum amplitude begins at a lower value at early ages and increases to a level similar to that observed for cone-driven ERGs in *Gnat1^-/-^* mice. In addition, rod bipolar cells in rd10 mice continue to function after rod degeneration by making synaptic contact with cones.

**CONCLUSIONS:** As rods die in rd10 retina, synapses between cones and bipolar cells are initially impaired, but signaling gradually increases to show similar efficacy as in healthy tissue. This increase in efficacy is due in part to rod bipolar cells making adventitious contacts with cones. We propose that this plasticity is a general feature of synaptic reorganization during rod-cell death and increases the ratio of photoreceptor to bipolar cell activity to compensate for rod loss.

---

In most inherited retinal degenerations, mutations in rod photoreceptor proteins cause rods to die. Cones then remain for some period before they eventually die and patients are fully blind. Over time these remaining cones retract their light-sensitive outer segments and synaptic pedicles, and they can persist for an extended period, permitting some light sensitivity in patients with geographic atrophy or other retinal degenerations ^1–5^. We recently demonstrated maintained visual function in the rd10 mouse model of retinal degeneration, in which the rods and then cones degenerate over a time course of 1-3 months ^6, 7^. Animals 4-6 weeks old have few rods, and many cones have rounded up and lack both outer segments and synaptic terminals ^8–12^. We showed that despite assuming a ‘dormant’ morphology, these cones nevertheless continue to produce light responses presumably from opsin expressed on their plasma membranes ^13^. Moreover, we observed light-evoked activity from both ON and OFF bipolar cells and horizontal cells even as cone synaptic pedicles retracted. The surprise was that retinal ganglion cell recordings produced only marginally affected sensitivity and time course despite profound changes in outer retinal sensitivity ^13^.

A potential basis for the relative maintenance of retinal ganglion cell sensitivity despite reduced outer retinal sensitivity might be the rewiring of cells in the outer retina to permit more conduits of information to reach the inner retina. Recently we showed that rod bipolar cells, which predominantly contact rods in WT retina, rewire to cones during rod degeneration ^14^. In our previous experiments on rd10 retinas, we recorded from a sample of cones and cone bipolar cells but could not determine how the physiology of the whole retina was changing as it degenerated. In this present work, we have used whole-retina electroretinograms (ERGs). Because the a-wave and b-wave are of opposite sign and temporally overlapping, we recorded the amplitudes of pharmacologically isolated a-waves and b-waves, which reflect the responses of photoreceptors and ON bipolar cells ^15^. The electroretinogram has been used to show the plasticity of bipolar cell responses during photoreceptor degeneration in heterozygous *P23H* (*Rho^P23H/+^*) mice ^16^ and for the *Y285x* mutation of the *PRPH2* (or peripherin-2) gene ^17^.

Here we show that in rd10 mice the ratio of the isolated b-wave to the a-wave amplitude is initially impaired but gradually increases as ERG amplitude decreases and photoreceptor loss progresses. Moreover, this ratio eventually reaches a value similar to that measured in *Gnat1^-/-^* retina ^14^. This observation is further evidence that degenerating cones maintain or reform connections in the outer plexiform layer, perhaps in an attempt to maximize the information available at the retinal output. We suggest that the maintenance of the b-wave to a-wave ratio is in part the result of rod bipolar cells reconnecting to cones, as we previously showed for *Rh^-/-^* mice lacking rhodopsin and rod signals ^14^. We propose that reconnection of rod bipolar cells to cones is a common homeostatic pathway across photoreceptor degenerations that is designed to increase the efficacy of photoreceptor-to-bipolar cell connectivity in the face of photoreceptor loss. We also propose that these additional photoreceptor connections may permit greater outer retinal activity to reach the retinal ganglion cells and extend light sensitivity in patients with photoreceptor degeneration.

## METHODS

### Mouse line and preparation

Rd10 mice of the C57BL6/J background were obtained from the Jackson Laboratory (Bar Harbor, Maine). *Gnat1^-/-^* mice, which lack the α subunit of rod transducin and therefore have no rod phototransduction, were used as controls. Mice were dark-adapted overnight and euthanized according to protocols approved by the Institutional Animal Care and Use Committee of the University of California, Los Angeles (Protocol 14-005), and in adherence to the ARVO Statement for the Use of Animals in Ophthalmic and Vision Research. Mouse eyes were isolated, hemisected under infrared illumination, and stored in a light-tight container suspended in bicarbonate-buffered Ames’ medium (A1420, Sigma) equilibrated with 5%CO_2_/95%O_2_ at 32°C. At the time of use, the retina was gently removed from the eyecup and prepared for physiological recordings.

### Tissue histology

Rd10 mice at P21 and P42 were euthanized and eyes were enucleated. Retinal orientation was established by cauterizing the superior cornea prior to enucleation. A small hole was made in the cornea with a No. 11 scalpel blade, and the eyes were placed in fixative solution containing 2% formaldehyde and 2.5% glutaraldehyde in 100 mM cacodylate buffer. After 60 min, the cornea and lens were removed, and eye cups were fixed overnight at 4°C. The following day the eyecups were rinsed 3 times (10 min each) in 100 mM cacodylate buffer. The tissue was post-fixed with 1% osmium tetroxide, dehydrated in a graded series of ethanol (50%, 60%, 70%, 80%, 90%, 95%, and 100%), and embedded in Epon resin at 60°C overnight. Semi-thin sections (1 µm) were cut from the inferior retina at 200 µm and 900 µm from the optic nerve head and stained with 0.5% Toluidine Blue in 1% sodium borate. Light micrographs were photographed with a Zeiss Axiophot microscope equipped with a 40x objective and a CoolSNAP digital camera.

### *Ex vivo* ERG recordings of isolated a-wave and b-wave

For ERG recordings, the retina was mounted with the photoreceptor side facing upward on filter paper (Millipore, 0.45 µm pore size) affixed to the bottom compartment of a perfusion chamber see ^18, 19^. One Ag/AgCl electrode was mounted in contact with solution on the ganglion-cell side of the retina, and another was situated in contact with the solution bathing the photoreceptors. The retinal tissue was superfused at a rate of 4 ml/min with Ames’ medium buffered with NaHCO_3_ and equilibrated with 95%O_2_/5%CO_2_ at pH 7.4. The osmolarity of the medium was adjusted to 284 mOsm with a vapor-pressure osmometer (Wescor, Logan, UT). Temperature was maintained at 35–38°C with an automatic temperature controller (Warner Instruments, Hamden, CT). To isolate the photoreceptor response, the solution was supplemented with 40 µM DL-AP4 and 100 µM BaCl_2_ (Millipore-Sigma, St Louis, MO, USA). The electrodes were connected to a DP-311 differential amplifier (Warner Instruments, Hamden, CT). Stimulus and background lights were delivered with a dual OptoLED light source (Cairn Research, Faversham, UK) coupled to a custom-built, dual-pathway, optical system for uniform, calibrated illumination of the preparation. The stimulus was provided by a 405-nm LED that was attenuated by absorptive neutral density filters. The optical system had a circular field-stop aperture in focus in the plane of the preparation, providing a uniform illumination of the entire retina. Recordings were low-pass filtered at 100 Hz and digitized at 1 kHz with a NI USB-6365, X Series DAQ Device (National Instruments Corp., Austin, TX). Data were collected with a MATLAB-based acquisition package (MathWorks, Natick, MA) with the Symphony Data Acquisition System (https://open-ephys.org/symphony/). Data analysis and plotting were done with a combination of the Iris DVA and custom MATLAB data analysis scripts.

### Patch-clamp Recordings from Bipolar Cells

To prepare retinal slices for recording, a piece of retina was embedded in 3% low-temperature gelling agar. The agar block was sliced in cold HEPES-buffered Ames’ media with a vibratome to obtain 200 μm-thick slices. Slices were made perpendicular to the retina to obtain a cross-section of retinal tissue with intact retinal circuitry. The retinal slice selected for recording was mounted on a recording dish; the slice was held in place by a slice anchor and moved to the microscope. The remaining retinal tissue and retinal slices were stored in a light-tight container with bicarbonate-buffered Ames’ medium and kept at 32°C. The tissue under the microscope was perfused with bicarbonate-buffered Ames’ medium and kept at 35°C. Rod bipolar cells were recognized from the distal position and morphology of their cell body and their bulbous synaptic terminals located in the most distal part of the inner plexiform layer ^20–24^. To document the morphology of the cells from which we made recordings, 100 μM of the dye Alexa750 (Thermo Fisher Scientific) was added to the recording pipette.

Whole-cell patch-clamp recordings were performed with an Axopatch 200B (Molecular Devices) patch-clamp amplifier. We used borosilicate glass micropipettes (12-16 MΩ) filled with a K-Asp internal solution. Series resistance was compensated at 75-80%. Light stimuli were delivered from a monochromatic 405-nm LED, calibrated as in previous studies for example ^24^. Electrophysiology data were filtered at 80 Hz, sampled at 10kHz, and acquired with Symphony and analyzed as for ERGs.

### Statistical Analysis

For ERG experiments, retinas were excluded if the a-wave signal-to-noise ratio (fitted a-wave R_max_ divided by the root-mean-square amplitude of the pre-flash baseline) was below 50. This threshold was set before statistical analysis, based on a clear gap in the distribution of signal-to-noise values, and excluded 2 retinas, leaving 21 retinas from 14 mice. Because multiple retinas were often recorded from the same mouse, age-related changes in R_max_, I_½_, and the b-wave/a-wave amplitude ratio were tested with linear mixed-effects models, with age (postnatal day) as a continuous fixed effect and mouse as a random intercept, using the fitlme function in MATLAB (R2024b). For display in Fig. 3B and 3C, flash strengths were grouped into intensity bins (for repeated flashes within 1.5-fold of each other, only the brighter was kept), and responses were averaged across retinas within each age group (P19-23, P26-30, P33-37, and P40-45); only bins containing at least 3 retinas and flashes up to 10^6^ photons µm^-2^ are shown. Data are presented as mean ± SEM, and p < 0.05 was considered significant.

## RESULTS

### Progression of degeneration in rd10 retinas

Understanding how the retina maintains light responsiveness during degeneration is critical to establish therapeutic interventions to protect vision. Previous work has shown that the rd10 mouse retina degenerates aggressively over the course of 6-7 weeks with changes in the structure of the outer retina ^6, 7^. Cone outer segments and pedicles are retracted between P30 and P45, resulting in a rounded structure often referred to as ‘dormant’ cones ^8–12^. In addition, dendrites of bipolar cells begin to retract over this window, but surprisingly cone synaptic membranes eventually begin to elaborate and house synaptic ribbons ^8, 25^. We sought to establish how these changes affect the whole-retina response to light.

To evaluate how the degeneration proceeds across the retina we considered early and late time points in the rd10 retina and evaluated retinal cross sections near and far from the optic nerve head (ONH) as shown in Fig. 1. At P21 rod degeneration has commenced and reveals thinning of the outer nuclear layer that is reasonably similar both near and far from the ONH. This degeneration becomes more prominent by P42 with greater rod loss near the center of the retina with rods remaining at the retinal edges. This finding corroborates previous studies showing a gradient of degeneration that proceeds from the center of the retina to the edges ^6, 7, 26^.

**Figure 1.**
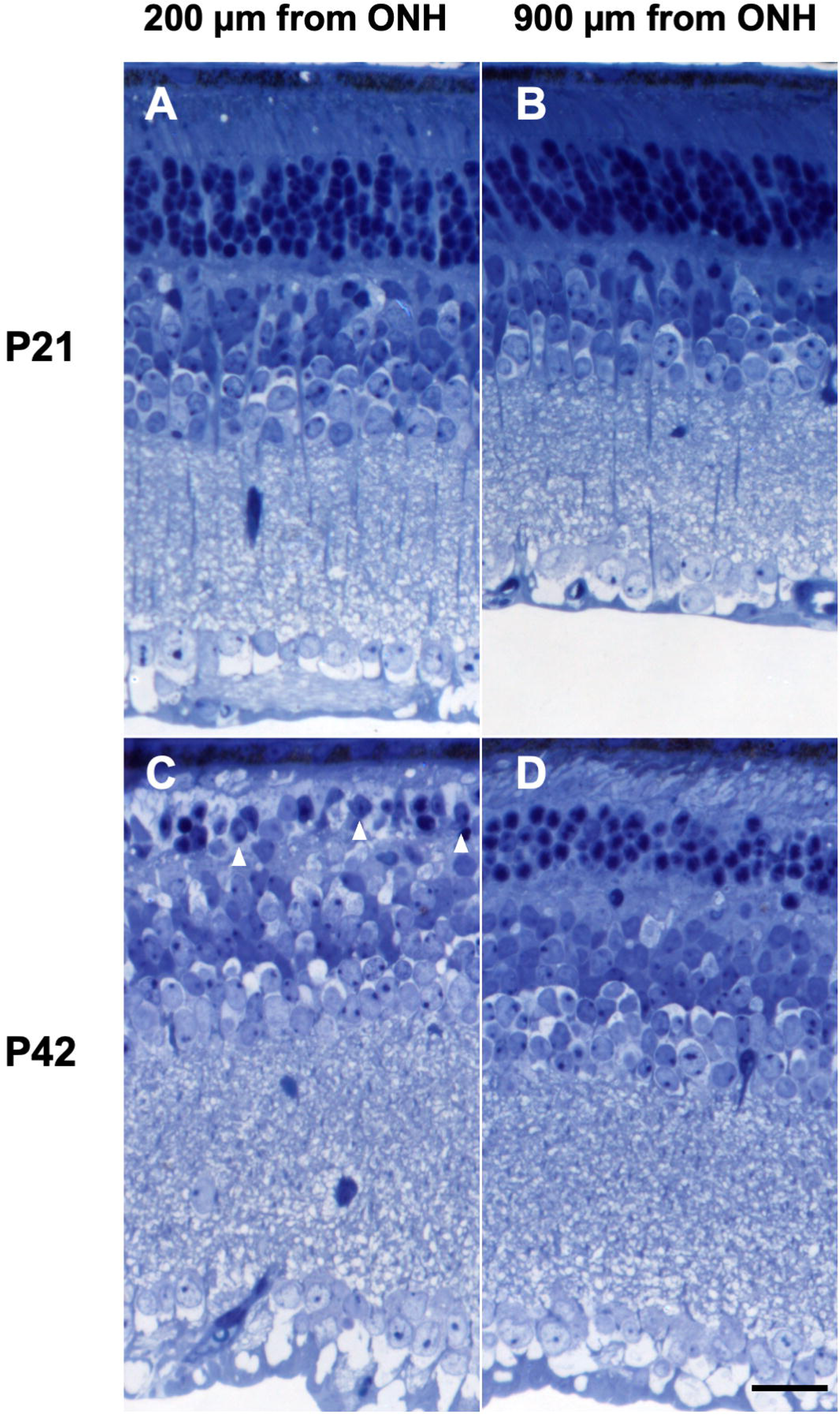
Degeneration of rd10 retina. Light micrographs of rd10 mice at P21 and P42 at different distances from the optic nerve head (ONH) in the inferior retina. Representative toluidine blue-stained semi-thin (1 µm) cross sections of rd10 mouse retina imaged at 40× magnification at 200 µm (A, C) and 900 µm (B, D) from the optic nerve head at P21 (A, B) and P42 (C, D). Arrowheads indicate cone photoreceptor nuclei. Scale bar = 20 µm.

### Responses of rod bipolar cells in rd10 retinas

As rod degeneration continues and bipolar cell dendrites begin to retract, we sought to determine the extent to which rod bipolar cells may contact the remaining cone photoreceptors. We recently reported that in retinas with a deleted rhodopsin gene (*Rh^-/-^*), rod bipolar cells make abundant connections with cones ^14^, a finding that extends to mice with the P23H mutation ^27^. To determine if rod bipolar cells also contact cones in rd10 mice, we made patch-clamp recordings from cell bodies whose position and morphology were similar to those of rod bipolar cells in WT retina ^14, 24, 28^. An example of such a recording at P35 is given in Fig. 2. The morphology of the cell was revealed by filling the patch pipette with the dye Alexa 750, which was then dialyzed into the cell during the recording. The cell in Fig. 2A has a nucleus and soma at the distal margin of the inner nuclear layer, with dendrites projecting to the very most proximal region of the inner plexiform layer, features typical for rod bipolar cells. Note that the retina has degenerated extensively at this time point, and the dendrites of the filled rod bipolar cells appear to splay outward. The responses of the cell in Fig. 2B are much less sensitive than is typical for rod bipolar cells, with a half-maximal response to a light of about 10^6^ photons μm^-2^ at 405 nm. This intensity is similar to responses observed for cone bipolar cells ^13^ and much brighter than for rod bipolar cells in WT retina, where half-maximal responses can be evoked by only 8-10 absorbed photons ^20^.

**Figure 2.**
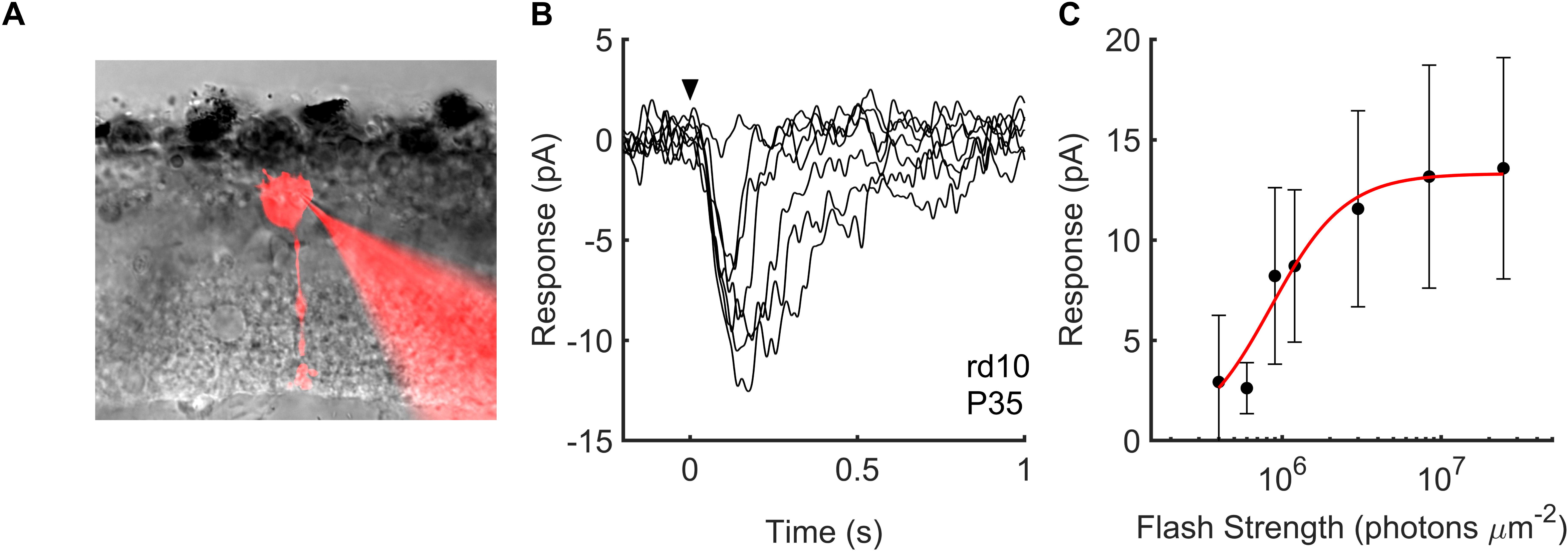
Light-evoked responses in rod bipolar cells of P35 rd10 retinas. **(A)** Individual rod bipolar cell filled with Alexa-750 in the recording pipette; note that the outer nuclear layer has almost entirely degenerated. **(B)** Responses of a representative rod bipolar cell in a P35 rd10 retina to 10-ms flashes at 405 nm (arrowhead); flash strengths were 4 x 10^5^, 6 x 10^5^, 9 x 10^5^, 1.2 x 10^6^, 3 x 10^6^, 8.4 x 10^6^, 2.4 x 10^7^, 7.3 x 10^7^ in photons µm^-2^. **(C)** Response–intensity data for 9 rod bipolar cells recorded from P35 rd10 retinas. Symbols give means ± SEMs. Data points have been fitted with Equation 1 with the following parameters: half-maximal intensity (*I_1/2_*, in photons µm^-2^) = 7.4 x 10^5^; maximal response amplitude (*R_max_*) = 16 pA; Hill coefficient (*n*) = 1.44.

In Fig. 2C, we plot response-intensity data from 6 cells with morphologies similar to those in Fig. 3A. The data have been fitted with the Hill equation,

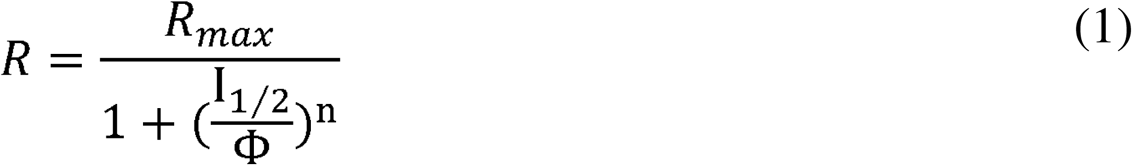

where *R* is the response in pA, *R_max_* is the maximum or saturating value of *R* to bright flashes, *I_½_* is the value of the stimulus intensity producing a half-maximal response, *Φ* is the flash intensity, and *n* is the Hill coefficient. Best-fitting values were *R_max_* = 16 pA and *I_½_* = 7.4 x 10^5^ 405-nm photons μm^-2^. The value of *R_max_* is smaller than for WT rod bipolar cells, whose maximum amplitude can often exceed several hundred pA. Amplitudes were also quite variable from cell to cell, probably reflecting the state of degeneration of the retina and perhaps the number of cones contacted. The sensitivity was also much lower, reflecting cone rather than rod input (see Discussion).

**Figure 3.**
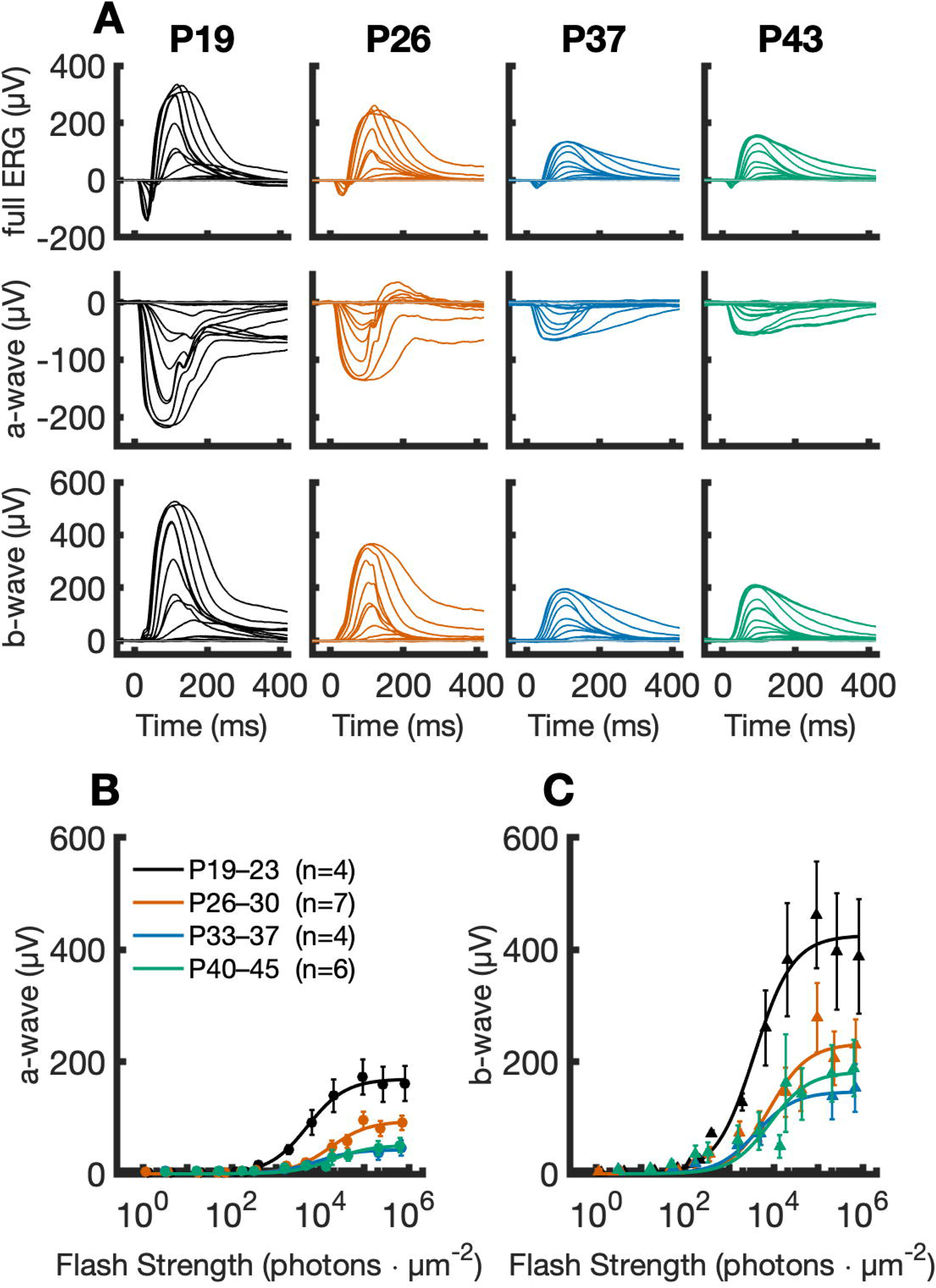
Representative ERG recordings and intensity-response functions across postnatal ages in rd10 mice. **(A)** Representative full-field ERG **responses to 20 ms, 405 nm flashes** from single retinas at P19 (black), P26 (orange), P37 (blue), and P43 (green). Each column shows the full ERG (top), isolated a-wave (middle), and isolated b-wave (bottom). Traces correspond to increasing flash intensities. Flash strengths were as follows (photons µm⁻²): P19, 1.3, 4.6, 22, 68, 125, 210, 439, 2.1 × 10^3^, 5.5 × 10^3^, 6.5 × 10^3^, 1.9 × 10^4^, 2.0 × 10^4^, 9.1 × 10^4^, 2.8 × 10^5^, and 8.8 × 10^5^; P26, 0.85, 7.9, 40, 81, 133, 450, 752, 3.8 × 10^3^, 1.1 × 10^4^, 1.3 × 10^4^, 4.3 × 10^4^, 1.0 × 10^5^, 5.1 × 10^5^, 1.7 × 10^6^, and 5.7 × 10^6^; P37, 3.2, 16, 53, 163, 301, 1.5 × 10^3^, 5.1 × 10^3^, 1.6 × 10^4^, 4.0 × 10^4^, 2.0 × 10^5^, 6.7 × 10^5^, and 2.1 × 10^6^; P43, 3.2, 16, 53, 163, 180, 301, 1.5 × 10^3^, 5.1 × 10^3^, 1.6 × 10^4^, 1.7 × 10^4^, 4.0 × 10^4^, 2.0 × 10^5^, 6.7 × 10^5^, 2.1 × 10^6^, and 2.3 × 10^6^. **(B)** Mean a-wave amplitude as a function of flash strength for P10-23 (black, n = 4), P26-30 (orange, n = 7), P33-37 (blue, n = 4), and P40-45 (green, n = 6). Points show mean ± SEM. Solid curves show Michaelis-Menten fits to the group-averaged data, plotted to illustrate the shape of the intensity-response relationship across age groups. **(C)** Mean b-wave amplitude as a function of flash strength, same format as B. Mean I_1/2_ ± SEM per age group, derived from Michaelis-Menten fits to individual retinas: for a-waves, P19–23 (6,600 ± 1,600 photons·µm^-2^), P26–30 (18,000 ± 4,400 photons·µm^-2^), P33–37 (14,000 ± 2,500 photons·µm^-2^), and P40–43 (31,000 ± 9,200 photons·µm-^2^); for b-waves, P19–23 (5,300 ± 1,700 photons·µm^-2^), P26–30 (11,000 ± 2,900 photons·µm^-2^), P33–37 (4,200 ± 1,000 photons·µm^-2^), and P40–43 (20,000 ± 7,300 photons·µm^-2^). A significant age-dependent increase in a-wave I_1/2_ was detected by linear mixed effects modelling (slope = 850 photons·µm^-2^/day, p = 0.03); b-wave I_1/2_ showed a similar trend that did not reach significance (slope = 537 photons·µm^-2^/day, p = 0.13). Data from 21 retinas from 14 rd10 animals.

### ERGs reveal maintained synaptic transmission to bipolar cells during rod degeneration

To evaluate the sensitivity across the whole retina, we performed *ex vivo* ERGs. In Fig. 3A on the top row, we show representative recordings of full ERGs at 19 days (black), 26 days (orange), 37 days (blue), and 43 days (green). We have isolated the photoreceptor-dependent a-wave (Fig. 3A middle row) by blocking bipolar cell responses with DL-AP4. The a-waves were then subtracted from the full ERG to obtain an ON bipolar cell-dependent b-wave (Fig. 3A lower row). Response waveforms were generated from a series of flashes of increasing intensity. In Fig. 3B, we have plotted the maximum response amplitude for the a-wave (circles) and b-wave (triangles) as a function of flash intensity. Maximal response amplitude declined significantly with age for both the a-wave (p < 0.001) and the b-wave (p = 0.03; Fig. 3B, C). Mean a-wave R_max_ fell from 164 ± 33 µV at P19–23 to 45 ± 14 µV at P33–37, and mean b-wave R_max_ from 406 ± 110 µV to 144 ± 41 µV, with no further decline at P40–45 (a-wave, 53 ± 13 µV; b-wave, 189 ± 47 µV). Accompanying the decline in the a-wave and b-wave amplitudes was a clear shift in the half maximal flash strength toward cone sensitivity values, which was apparent as early as P26. Under these conditions we expect that both a-waves and b-waves are driven by the remaining cones.

In Fig. 4, we have plotted all the experiments we did from 20 to 42 days post-natal, during the time in which rod degeneration in rd10 mice is proceeding ^6^. As described above, cones also undergo morphological changes during this time. By P45 most cones lose their synaptic pedicles and form rounded cell bodies ^8, 9, 29^ often referred to as “dormant”. Each of the symbols in Fig. 4 is a separate experiment.

**Figure 4.**
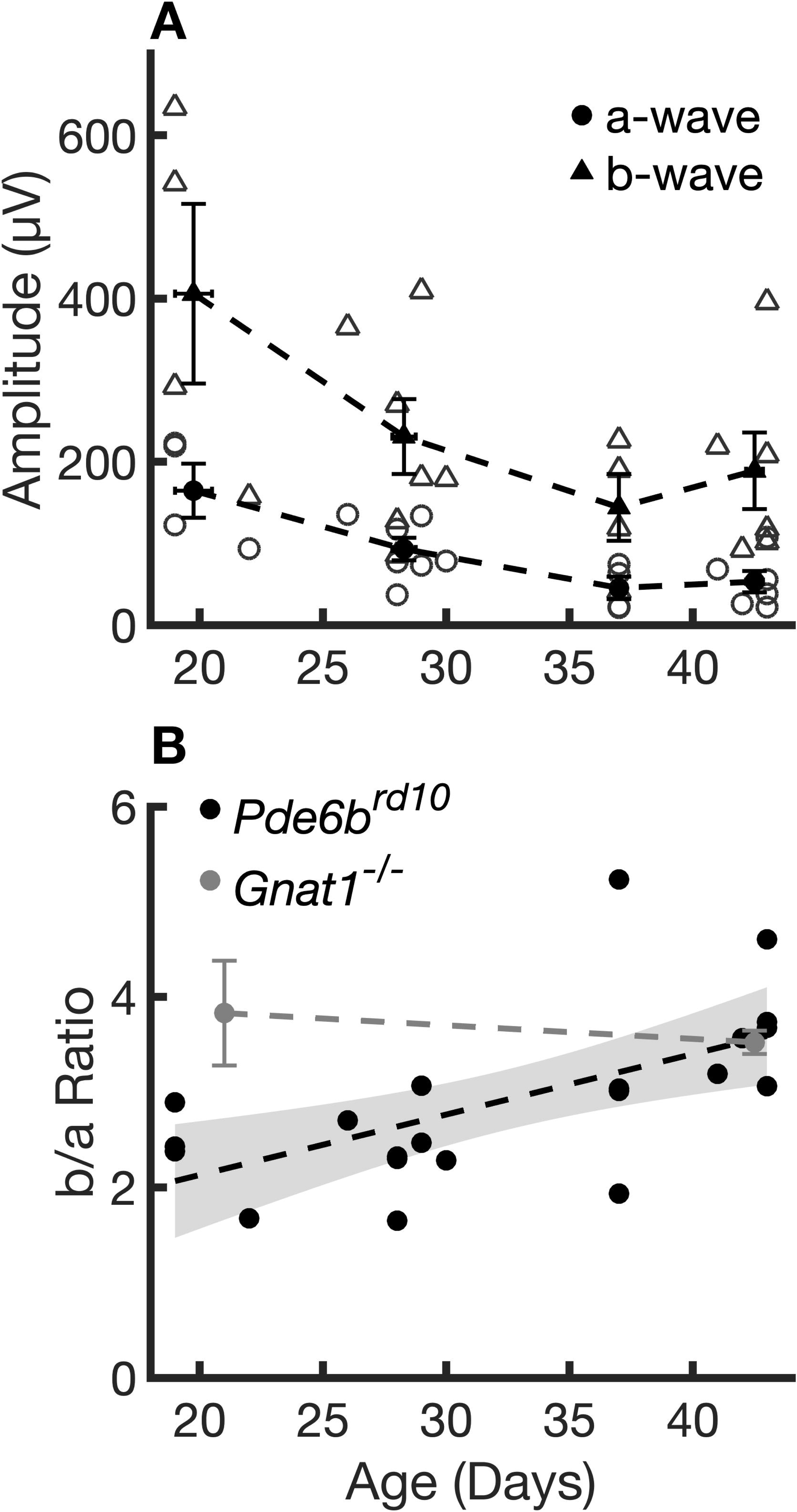
ERG response amplitude declines with age in rd10 mice while the b/a ratio increases. **(A)** Maximum ERG response amplitude (R_max_) of the a-wave (circles) and b-wave (triangles) as a function of postnatal age. Open symbols show individual retinas; filled symbols show mean ± SEM binned by age group (P19-23, n = 4; P26-30, n = 7; P33-37, n = 4; P40-45, n = 6) and amplitude. Dashed lines connect group means. (B) Ratio of b-wave to a-wave *R_max_* (*b/a* ratio) for individual rd10 retinas (black circles) and mean values for *Gnat1^-/-^*retinas (gray circles with SEMs; P21, n = 3; P42-43, n = 4). Dashed black line and shaded region show linear mixed effects model fit ± 95% confidence interval for rd10 (slope = 0.063 per postnatal day, p = 0.0023). The gray dashed line connects mean *Gnat1^-/-^* values at P21 and P42-43. R_max_ values were obtained from Michaelis-Menten fits to the response-intensity function of each retina. Data are from 21 retinas from 14 rd10 animals. Retinas with a signal-to-noise ratio below 50 (a-wave R_max_/baseline RMS) were excluded (2 retinas from 1 animal).

In Fig. 4A, we show the peak amplitude of a-wave and b-wave responses to saturating light intensities. These both show a progressive decrease produced by the gradual degeneration and death of the cones. In Fig. 4B, we provide the maximum amplitude ratio of b-waves to a-waves for the experiments similar to those shown in Fig. 3. The b-wave to a-wave ratio is a measure commonly used to evaluate synaptic efficacy in mouse models of deficient b-wave function ^16, 30^. The value for the b-wave to a-wave ratio at about P20 is approximately 2 in the rd10 retina, it gradually increases over the course of the degeneration to a value of nearly 4. This change can be observed in Fig. 4A for the b-wave amplitude, which appears to increase across the last two time points as the a-wave remains relatively constant. For comparison, control *Gnat1^-/-^* retinas maintained values of the b-wave to a-wave ratio just under 4 across this age range.

## DISCUSSION

Previous single-cell recordings have shown that degenerating cones in rd10 retinas, even without outer segments and synaptic terminals, continue to respond to light and can signal their responses downstream to bipolar and ganglion cells ^13^. To obtain a more complete picture of the progress of degeneration in these retinas, we have recorded responses of rod bipolar cells in retinal slices, and ERGs of isolated retina as a function of time during degeneration. We have pharmacologically isolated a-waves and b-waves to reflect photoreceptor and ON bipolar-cell activity ^15^. Our results show a progressive decrease in the amplitudes of the a-wave and b-wave with age (Fig. 3). The ratio of b-wave to a-wave amplitudes, which at P20 is lower than in *Gnat1^-/-^* control retina, surprisingly increases with age (Fig. 4). This observation suggests that at early stages of rd10 degeneration, the synaptic strength ratio between photoreceptors and bipolar cells is impaired, but that it can recover to levels comparable to control retinas with time. As cones are rounding up into dormant cell bodies and eventually dying, they nevertheless continue to be able to send their signals to the rest of the retina, perhaps in part from processes extending from the photoreceptors to second-order cells ^8^ including rod bipolar cells (Fig. 2). Our measurements begin at P20, at a time of rapid rod death and incipient cone degeneration. We cannot exclude the possibility that greater changes in the ratio of isolated b-wave and a-wave can occur at even earlier times, as the retina is adapting to changes in the number of functional rods^31^.

Previous experiments have shown that cone ON and OFF bipolar cells can continue to produce responses to light in degenerating rd10 retina ^13^, which remarkably display normal kinetics despite the retraction of the cone pedicle. It is possible that synapses are maintained as the degenerating cones elaborate new synaptic membrane over time ^8,13^. As we show in Fig. 2, rod bipolar cells can also begin to convey cone signals through the retina. We think the rod bipolar cell responses are the result of new synaptic contacts which contribute to the enhancement of the cone-driven b-wave (Fig. 4). Although rod bipolar cells even in WT retina can receive some cone synaptic input ^32, 33^, this input is small consisting of only a few synapses. We have previously recorded from rod bipolar cells in *Gnat1^-/-^* retina, which have no rod signals and should reveal any physiologically significant cone input to the rod bipolar cells ^14^. Our results show that the majority of rod bipolar cells give little evidence of cone input in *Gnat1^-/-^* retina. It is therefore likely that these P35 rd10 bipolar-cell responses result from new synaptic input rather than from input present before degeneration began.

Our findings show that the electrical activity indicated by our earlier single-cell recordings from photoreceptors and retinal interneurons is likely to reflect changes occurring within the whole of the rd10 retina. The fact that cone input to rod bipolar cells parallels similar phenomena in *Rh^-/-^*^14^ and rhodopsin *P23H* heterozygotes ^27^, suggests that new synaptic contacts between cones and rod bipolar cells may be a common response to rod cell death. These findings reinforce a larger body of evidence of homeostatic plasticity during degeneration ^34^. Although changes in synaptic organization during degeneration were previously thought to be deleterious ^35^, there is now increasing evidence that these changes are beneficial and serve to maintain as much vision as possible during early and intermediate stages of the disease ^1–4^.

## Acknowledgements

We thank Isabelle Rieke-Wey for technical assistance and Rikard Frederiksen for reading a draft of the manuscript and for helpful discussion.

